# mPTP regulator Cyclophilin D modulates keratinocyte metabolism and reactive oxygen species levels to promote epidermal differentiation

**DOI:** 10.64898/2026.12.11.771884

**Authors:** Matthew Hunt, Monica Torres, Ritu Bansal, Evan P Taddeo, Cynthia Shu, Orian S Shirihai, Nuoqi Wang, Etty Bachar-Wikström, Jakob D Wikström

## Abstract

The mitochondrial permeability transition pore (mPTP), regulated by cyclophilin D (CypD, encoded by *PPIF*), controls the movement of molecules within mitochondria, and has previously been shown to contribute to the pathogenesis of various diseases by promoting cell apoptosis and necrosis following sustained activity. Here, we identify CypD-mediated mPTP activity as a positive regulator of epidermal differentiation. Single-cell RNA-seq analysis of healthy, non-lesional and lesional psoriasis skin revealed progressive upregulation of *PPIF* along the basal-to-supraspinous keratinocyte trajectory, with *PPIF* co-expressed with keratinisation programmes. *In vitro* analysis revealed an increase in mPTP activity and mitochondrial mass in calcium-induced differentiating keratinocytes, and subsequent genetic perturbation of *PPIF* demonstrated the impairment of keratinocyte differentiation with diminished mPTP activity, alongside decreases in oxidative metabolism and mitochondrial reactive oxygen species levels. The enhancing effect of mPTP activity and CypD levels on keratinocyte differentiation was confirmed using *Ppif^-/-^* and *Ppif^+/-^* mouse models. These findings establish the mPTP as an important physiological mediator of keratinocyte differentiation and identify CypD as a candidate target in skin diseases characterised by epidermal differentiation defects such as psoriasis.

## Introduction

The skin epidermis is a protective and self-renewing epithelium predominantly composed of keratinocytes, and functions as a barrier against excessive water loss and external damage. The epidermal layer undergoes excessive cell division whereby proliferative basal layers differentiate as they migrate upwards and form the spinous layer of epidermis(*1*). Mitochondria play important roles in keratinocyte differentiation and function in general, primarily mediated by regulating changes in metabolism, as well as both reactive oxygen species (ROS) and Ca^2+^ levels(*2, 3*). Specifically, basal and proliferating keratinocytes rely on glycolytic metabolism, reflecting the basal hypoxic environment of the lower epidermis and high adaptive energy demand of proliferating cells(*4*), whilst keratinocytes undergoing early- and mid-differentiation shift towards more oxidative metabolism dependencies. This is underscored by increases in both ROS and Ca^2+^ levels, which promote keratinocyte differentiation through the promotion of Notch and β-catenin pathway signalling(*5–7*). Finally, mitochondria in terminally differentiating keratinocytes undergo increased Drp1-mediated mitochondrial fragmentation and subsequent degradation through NIX-mediated mitophagy(*8*). Highlighting the important role of mitochondria in keratinocyte differentiation, genetic inactivation of mitochondrial transcription factor A (TFAM) in mouse skin led to the downregulation of keratinocyte differentiation without impairing basal keratinocyte maintenance(*5*).

The mitochondrial permeability transition pore (mPTP) is a non-selective channel regulated by cyclophilin D (CypD) within the inner mitochondrial membrane (IMM)(*9*). Through the facilitation and regulation of the rapid exchange of molecules between the mitochondrial matrix and cytosol, mPTP maintains mitochondrial and thus cellular homeostasis, including by regulating ROS balance(*9*). Herein, dysfunctional regulation of mPTP activity in the form of sustained opening leads to apoptotic or necrotic cell death characterised by mitochondrial matrix swelling, electron transport chain (ETC) uncoupling, and cytochrome c release(*10*), and has been described in the pathogenesis of ischemia-reperfusion injury(*11*), muscular dystrophy(*12*), and neurodegenerative diseases(*13*), amoung others. By contrast, inhibition of CypD activity and subsequent impaired mPTP opening was recently shown to promote the survival of senescent cells(*14*). In addition, our previous work demonstrated that CypD upregulation was linked to improved keratinocyte and fibroblast migration as well as extracellular matrix (ECM) remodelling in the context of wound healing(*15*). These studies collectively highlight the importance of co-ordinated mPTP activity in cellular function and pathology, including in dermatological contexts.

Given that mitochondrial function is known to play vital roles in the co-ordination of keratinocyte differentiation, and the fact that mPTP activity has been shown to safeguard mitochondrial homeostasis, we hypothesize that CypD function and mPTP activity could play important roles in the metabolic and oxidative stress regulation that underpins keratinocyte differentiation. Of note, genetic and pharmaceutical inhibition of mPTP opening promoted mitochondrial maturation and lowered ROS levels to enhance myocyte differentiation(*16*). However, as of yet, the role of the mPTP in keratinocyte differentiation remains unexamined.

In this study, we demonstrate that mPTP activity promotes keratinocyte differentiation. Using single-cell RNA-seq (scRNAseq) analyses of human skin biopsies, we demonstrate the upregulation of *PPIF* expression alongside elevated mitochondrial mass in differentiating and differentiated keratinocytes, and show that increased CypD levels and mPTP activity result in enhanced keratinocyte differentiation *in vitro.* Genetic perturbation of CypD impaired keratinocyte and epidermal differentiation both *in vivo* and *in vitro*, and CypD-linked increases in metabolism and mitochondrial ROS production were linked to enhanced differentiation. These findings suggest a mechanism whereby co-ordinated mPTP activity plays important roles in keratinocyte differentiation, and reveals a therapeutic strategy for the treatment of skin diseases underpinned by keratinocyte differentiation abnormalities such as psoriasis.

## Results

### Epidermal differentiation is associated with increased CypD expression and mPTP activity

In order to investigate CypD expression in differentiating keratinocytes in both healthy skin and skin from individuals with psoriasis, in which keratinocytes exhibit impaired keratinocyte differentiation as well as hyper-proliferation (*17*), scRNA-Seq data (GSE173706) (*18*) of biopsies from both healthy as well as matched lesional and non-lesional psoriasis human skin was analysed. Firstly, we examined the expression of *PPIF* across the mapped three keratinocyte clusters, which entailed undifferentiated (basal) as well as more differentiated (spinous and then supraspinous) keratinocyte states across the three conditions (**Figures 1a and 1b**). Comparison of *PPIF* expression demonstrated a significant increase in the differentiated keratinocyte clusters in lesional psoriasis biopsies, with trends in non-lesional psoriasis biopsies (**Figure 1c**). Next, Pseudotime analysis demonstrated a clear trend towards increased *PPIF* expression in basal through to supraspinous keratinocytes within the three conditions, with *PPIF* expression peaking at the highest Pseudotime rank (**Figures 1d and 1e**). In order to investigate the cellular and molecular mechanisms associated with *PPIF* expression across the clusters and conditions, we next performed gene enrichment analysis of genes significantly co-expressed with *PPIF* (**Supplementary Figures 1a-d**). As expected, *PPIF* was significantly positively co-expressed with genes involved in keratinocyte differentiation and keratinisation in spinous and supraspinous cells in lesional psoriasis biopsies, as well as metabolic pathways (**Figure 1f**).

**Figure 1.**
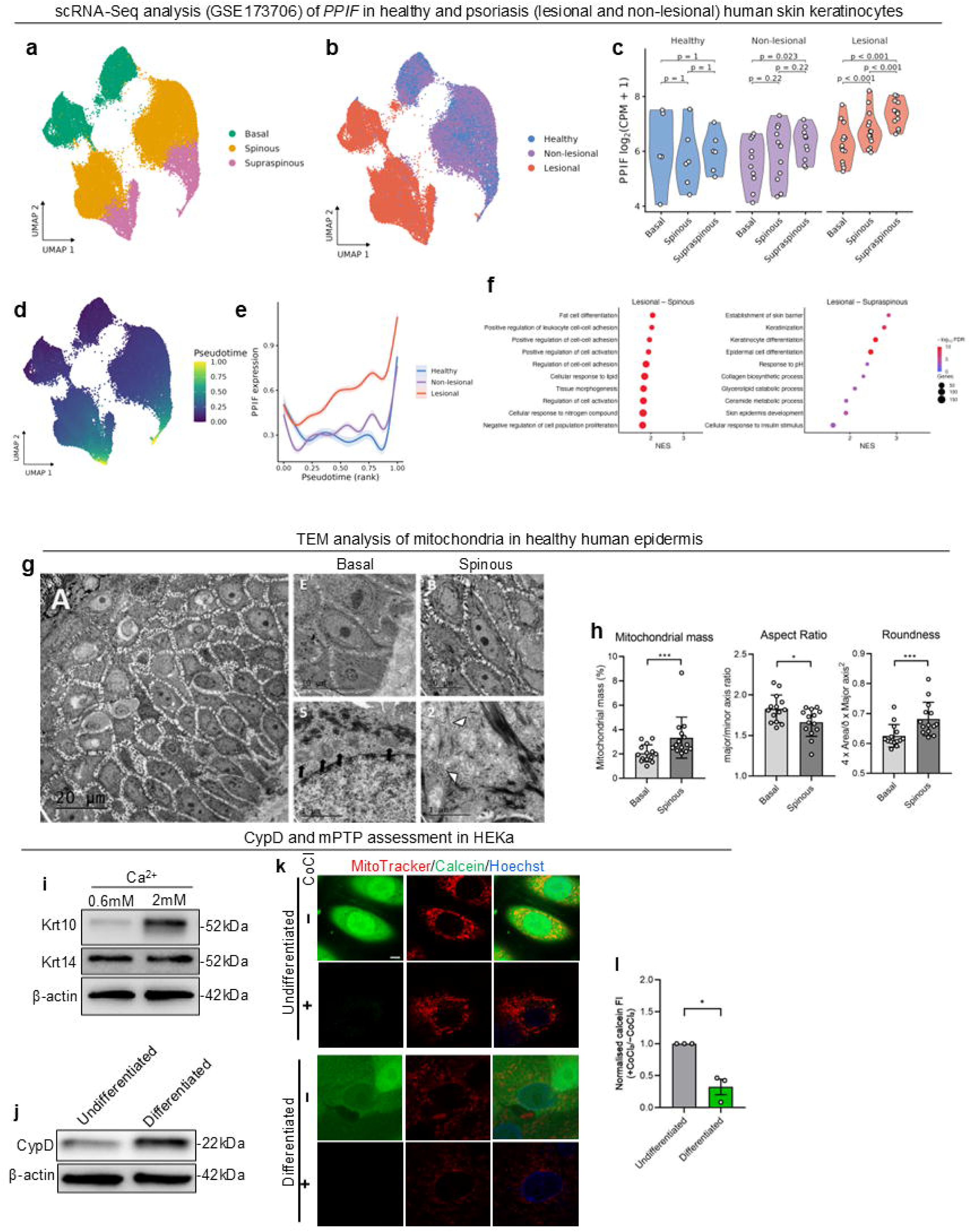
Epidermal differentiation is associated with increased CypD expression and mPTP activity. (**a-b**) UMAP plot depicting the (**a**) three keratinocyte cell clusters and (**b**) three conditions. (**c**) Violin plot comparing the expression of *PPIF* expression between keratinocyte clusters in the three conditions. (**d-e**) *PPIF* expression trajectory depicted in a (**d**) Pseudotime UMAP and (**e**) trace plot. (f) Enrichment analysis of the top significantly upregulated genes co-expressed with *PPIF* in supraspinous keratinocyte clusters in healthy and lesional samples. (g) Representative TEM of mitochondrial morphology in basal and upper layers of healthy human skin. Scale bar = 20µm. Unpaired t-test. (h) Quantification (mean ± SEM) of mitochondrial mass, aspect ratio, and mitochondrial roundness from TEM imaging of healthy human skin. Unpaired student’s t-test. (i) Representative immunoblot of Krt10, and Krt14 in Ca^2+^ normal and high HEKa cells. (j) Representative immunoblot of CypD in undifferentiated and differentiated HEKa. (**k-l**) Representative fluorescence images and (**l**) quantification (mean ± SEM) of live cell mPTP opening Calcein assay. Scale bar = 5µm. Paired student’s t-test. Dots depict the average of biological replicates containing 15 cells. *** = p < 0.001, * = p < 0.05.

As mPTP opening and CypD activity are linked to mitochondrial state (*9*), we next investigated whether differentiating keratinocytes displayed alterations in mitochondrial mass and morphology through transmission electron microscopy (TEM) analysis of healthy human skin (**Figure 1g**). Here, whilst mitochondrial mass was significantly increased in keratinocytes in the spinous compared to basal epidermal layer, these keratinocytes displayed a significantly reduced aspect ratio and significantly increased roundness (**Figure 1h**). Next, using adult primary human epidermal keratinocytes (HEKa) cultured in either normal (0.6mM) or high (2mM) Ca^2+^ concentrations for 72 hours, we sought to investigate whether CypD activity and mPTP opening was elevated in differentiating keratinocytes *in vitro*. Firstly, Western blot (WB) analysis of Krt10 and Krt14 confirmed that high Ca^2+^ increased Krt10:Krt14 protein levels, indicative of elevated keratinocyte differentiation (**Figure 1i**). As such, high Ca^2+^ HEKa are herein referred to as ‘differentiated’, and normal Ca^2+^ HEKa as ‘undifferentiated’. Live cell imaging of mitochondrial morphology and membrane potential (ΔΨ^m^) (**Supplementary Figure 1e**) confirmed the significant increase in mitochondrial mass and trend toward a fragmented mitochondrial morphology in differentiating keratinocytes (**Supplementary Figure 1f**), as well as demonstrated a significant increase in ΔΨ^m^ (**Supplementary Figure 1g**). Next, WB assessment of CypD demonstrated an increase in CypD protein expression in differentiating HEKa when compared to undifferentiated (**Figure 1j**). As mPTP opening is dependent on more than simply CypD levels, we then investigated the mPTP opening potential in differentiated and undifferentiated HEKa through a Calcein quenching assay (**Figure 1k**). This demonstrated a significant reduction in the ratio of Calcein fluorescence intensity (FI) in cobalt chloride quenched vs non-quenched differentiated compared to undifferentiated HEKa (**Figure 1l**), indicative of enhanced mPTP opening in these cells. Collectively, these results suggest that mPTP opening is enhanced in differentiated keratinocytes, both in healthy and diseases contexts.

### *PPIF* downregulation leads to impaired keratinocyte differentiation

We next sought to investigate whether genetic modulation of *PPIF* and subsequent mPTP activity impacted keratinocyte differentiation (**Figure 2a**). WB assessment of CypD and keratinocyte differentiation markers firstly confirmed that knockdown (KD) of *PPIF* reduced CypD protein levels when compared to negative control, whilst *PPIF* overexpression (OE) increased CypD levels compared to pCMV6 control (**Figures 2b and 2c**). Next, Calcein quenching assay assessment confirmed that *PPIF* KD impaired and *PPIF* OE elevated mPTP opening compared to their respective controls (**Figures 2d and 2e**). In addition, assessment of mitochondrial morphology and ΔΨ^m^ demonstrated no significant difference in ΔΨ^m^ between *PPIF* KD and Neg HEKa (**Figure 2f**), although *PPIF* OE HEKa had a significantly lower ΔΨ^m^ than pCMV6 HEKa (**Figure 2g**). *PPIF* KD had a significantly higher and *PPIF* OE a significantly lower aspect ratio when compared to their respective controls (**Supplementary Figures 2a and 2b**).

**Figure 2.**
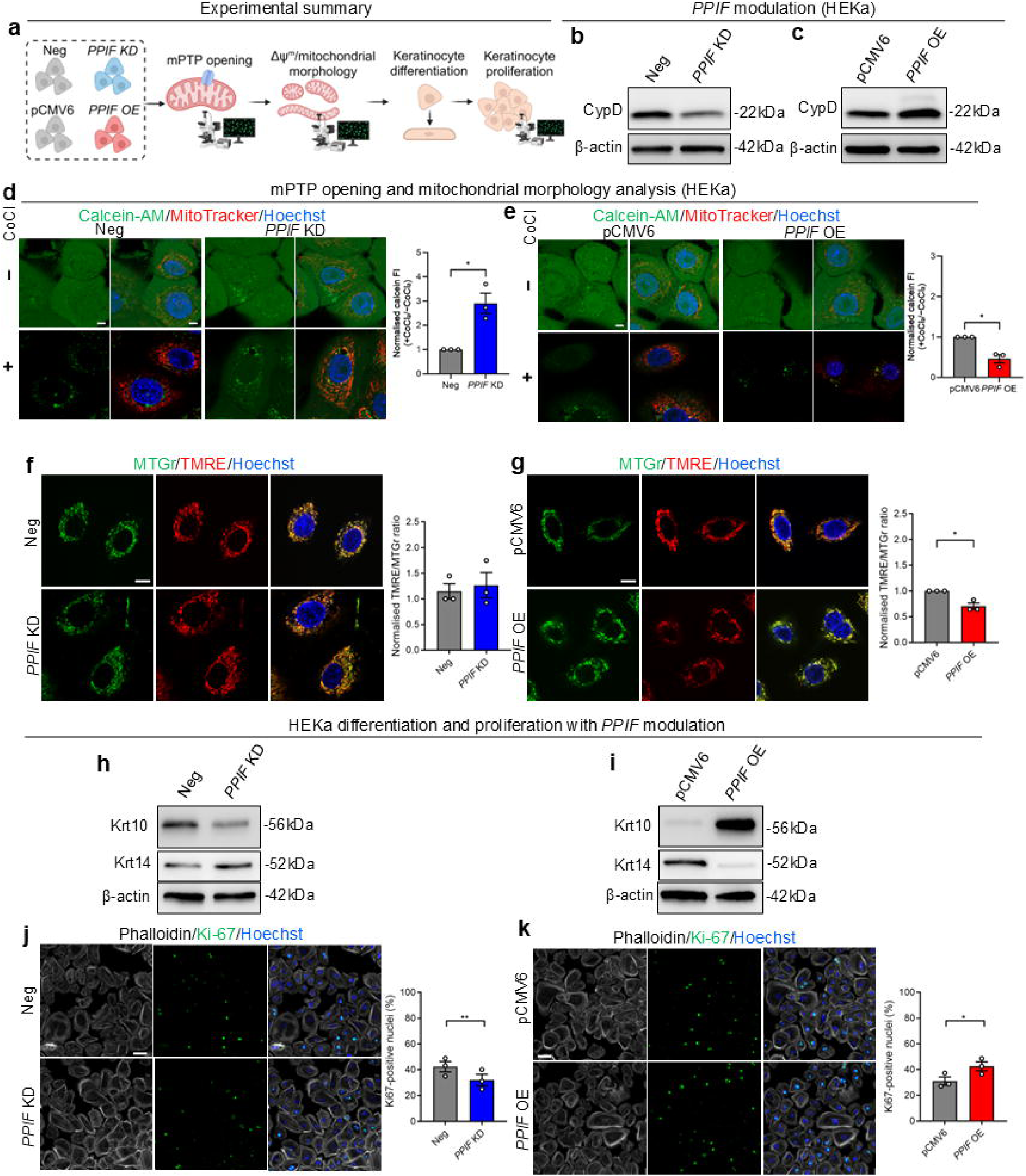
*PPIF* downregulation leads to impaired keratinocyte differentiation. **(a)** Schematic depicting the experimental setup. (**b-c**) Representative immunoblots showing CypD protein expression in (**b**) *PPIF* KD and Neg HEKa, as well as (**c**) *PPIF* OE and pCMV6 HEKa. (**d-e**) Representative fluorescence images and quantification (mean ± SEM) of live cell mPTP opening Calcein assay in (**d**) *PPIF* KD and Neg HEKa, as well as (**e**) *PPIF* OE and pCMV6 HEKa. Scale bar = 5µm. (**f-g**) Representative fluorescence images and quantification (mean ± SEM) of live cell mitochondrial morphology and ΔΨ^m^ imaging in (**f**) *PPIF* KD and Neg HEKa, as well as (**g**) *PPIF* OE and pCMV6 HEKa. Scale bar = 5µm. MTGr = MitoTracker Green. (**h-i**) Representative immunoblots showing Krt10 and Krt14 protein expression in (**h**) *PPIF* KD and Neg HEKa, as well as (**i**) *PPIF* OE and pCMV6 HEKa. (**j-k**) Representative fluorescence images and quantification (mean ± SEM) of Ki-67 IF in (**j**) *PPIF* KD and Neg HEKa, as well as (**k**) *PPIF* OE and pCMV6 HEKa. Scale bar = 10µm. Paired t tests. ** = p < 0.01, * = p < 0.05.

Subsequently, protein expression of Krt10 (differentiating) and Krt14 (basal) were significantly altered with response to *PPIF* modulation. Here, *PPIF* KD HEKa had higher Krt14 and lower Krt10 compared to Neg HEKa, whereas *PPIF* OE displayed the inverse when compared to pCMV6 HEKa (**Figures 2h and 2i**). Finally, as proliferation is another process co-regulated with differentiation during epidermal renewal, we quantified HEKa proliferation through Ki-67 immunofluorescence (IF). This demonstrated a significant downregulation in *PPIF* KD (**Figure 2j**) and significant upregulation of Ki-67 positive nuclei in *PPIF* OE HEKa (**Figure 2k**) when compared to their respective controls. Collectively, these results indicated that *PPIF* expression, mPTP activity, and lower ΔΨ^m^ enhances keratinocyte differentiation *in vitro*.

### Impaired epidermal differentiation in *Ppif* knockout mouse models

In order to validate whether perturbation of *PPIF* leads to impaired keratinocyte differentiation, we utilised mouse models with either heterozygous (*Ppif^+/-^*) or full (*Ppif^-/-^*) knockout (KO) of *Ppif* and compared different assessments of keratinocyte differentiation with wild-type (WT) mice (**Figure 3a**). Firstly, EM (**Figure 3b**) and H&E (**Figure 3c**) assessment of epidermal thickness in trunk skin biopsies demonstrated a significant decrease in both *Ppif^+/-^* and *Ppif^+/-^* mice compared to WT (**Figure 3d**). This was additionally confirmed through H&E analysis of epidermal thickness in ear skin biopsies (**Supplementary Figures 3a and 3b**). Finally, IF analysis of Krt10 staining additionally demonstrated a significant decrease in Krt10 thickness in *Ppif^+/-^* and *Ppif^+/-^* mice compared to WT, both in trunk (**Figures 3e and 3f**) and ear skin biopsies (**Supplementary Figures 3c and 3d**).

**Figure 3.**
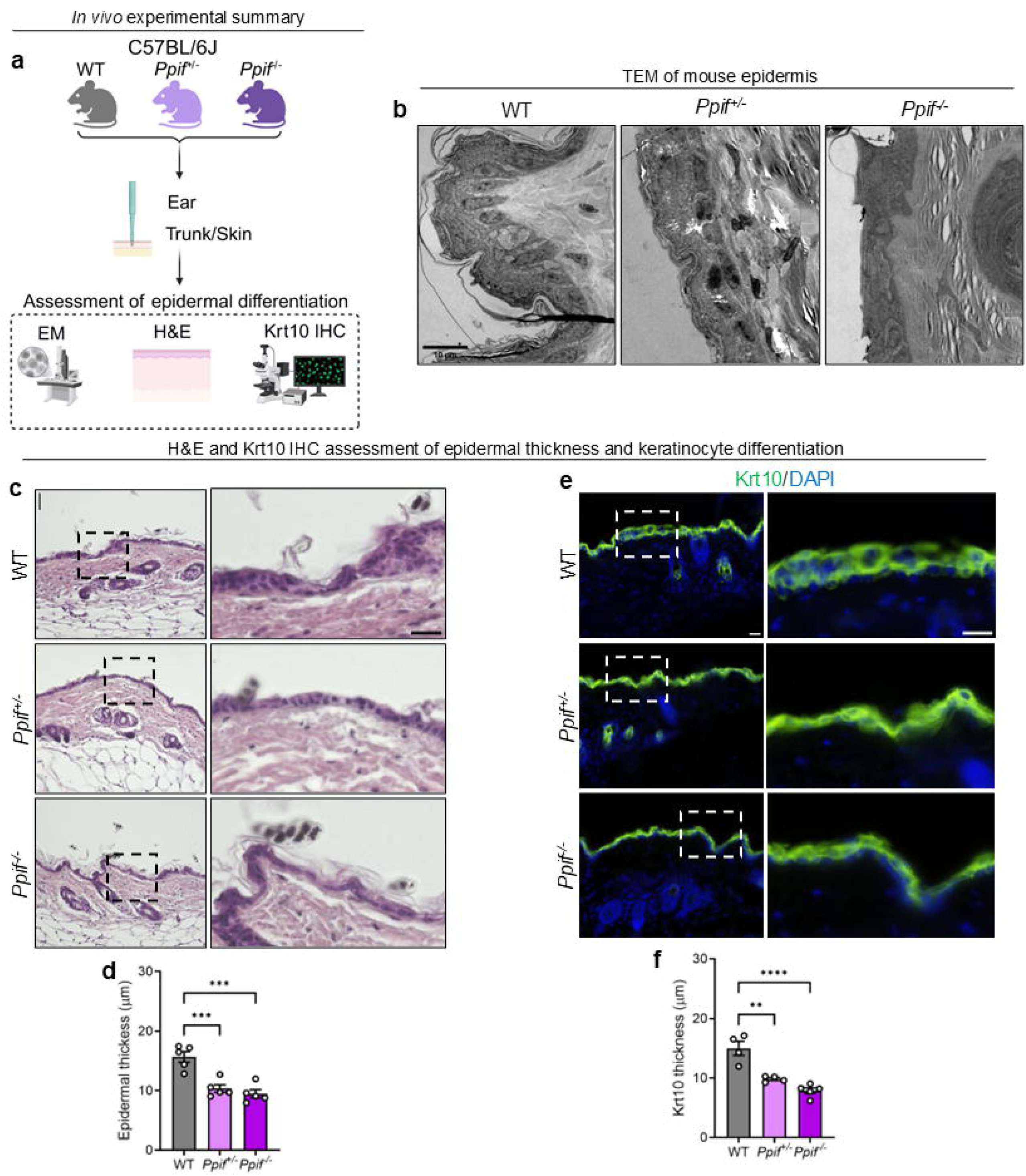
Impaired epidermal differentiation in *Ppif* knockout mouse models. **(a)** Schematic showing the *in vivo* mouse model experimental setup. (**b-c**) Representative TEM images and (**c**) quantification (mean ± SEM) of epidermal thickness in healthy human skin. Scale bar = 10µm. Unpaired t-tests. (**d-e**) Representative H&E and (**e**) quantification (mean ± SEM) of epidermal thickness in WT, *Ppif^+/-^* and *Ppif^-/-^* trunk skin. Scale bar = 200µm (full size), 50µm (zoom). (**f-g**) Representative fluorescence images and (**g**) quantification (mean ± SEM) of Krt10 thickness in WT, *Ppif^+/-^* and *Ppif^-/-^* trunk skin. Scale bar = 200µm (full size), 50µm (zoom). One-way ANOVA. *** = p < 0.001, ** = p < 0.01. Each dot depicts a biological replicate.

### *PPIF* and mPTP activity upregulates oxidative metabolism and reactive oxygen species levels to promote keratinocyte differentiation

To investigate the mechanistic link between enhanced mPTP activity and keratinocyte differentiation, we evaluated the role of key mitochondrial functions in keratinocyte differentiation. Metabolic assessment of differentiated, *PPIF* KD, and *PPIF* OE HEKa demonstrated firstly that differentiated HEKa have both higher oxidative and glycolytic metabolism when compared to undifferentiated (**Figures 4a and 4b**). Subsequently, *PPIF* KD decreased both oxidative and glycolytic metabolism (**Figures 4c and 4d**), whilst *PPIF* OE elevated both (**Figures 4e and 4f**). Of note, the change on oxidative metabolism was more pronounced than that of glycolytic in all models. Next, quantification of mitochondrial reactive oxygen species (ROS) through live cell MitoSOX Red imaging demonstrated that KD of *PPIF* significantly decreased (**Figure 4g**), and *PPIF* OE significantly increased (**Figures 4h**) mitochondrial ROS levels. Finally, in order to determine whether these *PPIF*-mediated alterations in metabolism and ROS production resulted in changes to the initiation of keratinocyte differentiation, we performed WB analysis of Krt10 and Krt14 in Neg and *PPIF* KD HEKa that were treated with glycolysis (2-DG), ATP-linked respiration (oligomycin), or mitochondrial ROS (MitoTEMPO) inhibitors for 6 hours before 18 hours in high Ca^2+^. Previous data confirmed the metabolic and ROS changes induced in HEKa cells through similar treatment (*19*). This demonstrated that inhibition of ATP-linked respiration with oligomycin and increased mitochondrial ROS scavenging with MitoTEMPO reduced the Krt10:Krt14 ratio in Neg HEKa when compared vehicle control. Krt10:Krt14 was consistently lower with all treatments in *PPIF* KD than in vehicle-treated Neg HEKa (**Figure 4i**), collectively indicating the differentiation-enhancing of oxidative metabolism and mitochondrial ROS.

**Figure 4.**
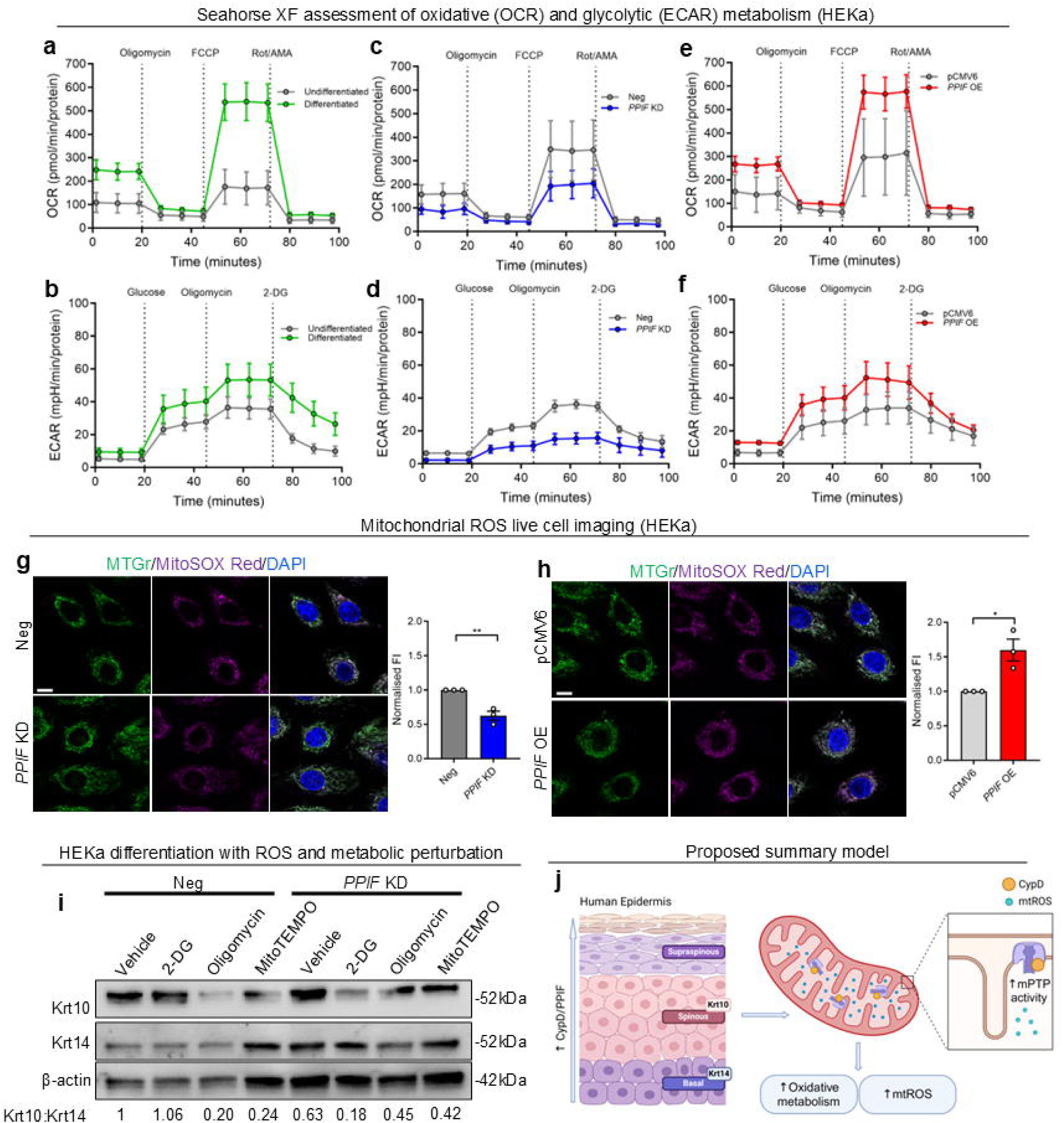
*PPIF* and mPTP activity upregulates metabolism and reactive oxygen species levels to promote keratinocyte differentiation. (**a-b**) OCR and (**b**) ECAR measurements in undifferentiated and differentiated HEKa. (**c-d**) OCR and (**d**) ECAR measurements in Neg and *PPIF* KD HEKa. (**e-f**) OCR and (**f**) ECAR measurements in Neg and *PPIF* KD HEKa. (**g-h**) Representative fluorescence images and quantification (mean ± SEM) of MitoSOX Red in (**g**) Neg and *PPIF* KD HEKa, as well as (**h**) pCMV6 and *PPIF* OE HEKa. Scale bars = 5µm. Paired t-test. (**i**) Representative immunoblots and quantification (mean ± SEM) of Krt10 and Krt14 protein levels in Neg and *PPIF* KD HEKa treated high Ca^2+^ for 24 hours following 6-hour pre-treatment with glycolysis (2-DG), ATP-linked respiration (oligomycin), and mitochondrial ROS (MitoTEMPO) inhibitions. Two-way ANOVA. (**j-k**) Quantification (mean ± SEM) of (**j**) keratinocyte differentiation and (i) oxidative stress and antioxidant markers gene expression in Neg and *PPIF* KD HEKa treated high Ca^2+^ for 24 hours following 6 hour pre-treatment with glycolysis (2-DG), ATP-linked respiration (oligomycin), and mitochondrial ROS (MitoTEMPO) inhibitions. Two-way ANOVA. ** = p < 0.01, * = p < 0.05.

## Discussion

Here, we report that CypD expression and linked mPTP activity promotes keratinocyte differentiation, and that this process is underscored by mPTP-linked increases in oxidative metabolism and mitochondrial ROS production. This is supported by the demonstration of increased *PPIF* gene expression in differentiating keratinocytes derived from scRNA-seq analysis of healthy and psoriasis skin, and subsequent *in vivo* and *in vitro* confirmation of diminished signatures of keratinocyte differentiation following genetic perturbation of *Ppif*/*PPIF* levels. Mechanistically, KD of *PPIF* impaired oxidative metabolism and mitochondrial ROS levels, with the converse seen with *PPIF* OE within HEKa cells, whilst impaired oxidative metabolism and mitochondrial ROS was shown to impair early HEKa differentiation.

A central finding of this study is the assignment of a constructive, physiological role to a channel that has been characterised almost exclusively as an effector of cell death. The mPTP is best known from contexts in which its sustained opening is detrimental to cell health and promotes pathology, such as ischaemia-reperfusion injury (*11*), muscular dystrophy (*12*), and neurodegenerative diseases (*13*). In these contexts, sustained mPTP opening is associated with mitochondrial matrix swelling, ETC uncoupling, and cytochrome c release, ultimately promoting cell apoptosis and necrosis (*10*). Our data instead position CypD-dependent mPTP activity as a feature of normal epidermal homeostasis, in which pore opening accompanies the keratinocyte differentiation programme. Two observations argue that what we measure is transient flickering rather than persistent opening. Firstly, *PPIF* OE keratinocytes displayed a significantly reduced ΔΨ^m^ yet remained viable and showed enhanced differentiation markers, a combination incompatible with the irreversible ΔΨ^m^ depolarisation that precedes mPTP-mediated death. Secondly, the magnitude of effect changed in line with gene dosage *in vivo*, where *Ppif*^+/-^ and *Ppif*^-/-^ mice both displayed thinner epidermis and reduced Krt10 thickness, rather than exhibiting the threshold behaviour expected of a death switch.

In assessing how mPTP opening leads to elevated keratinocyte differentiation, our data support a model in which CypD-dependent pore flickering elevates mitochondrial ROS, which in turn feeds the established ROS-dependent differentiation programme in keratinocytes. Mitochondrial ROS have previously been shown to be required for epidermal differentiation and hair follicle development, acting at least in part through Notch and β-catenin signalling, and genetic inactivation of TFAM in mouse skin impairs differentiation without compromising basal keratinocyte maintenance (*5*). Our MitoTEMPO and oligomycin experiments place CypD upstream within this axis: scavenging mitochondrial ROS or inhibiting ATP-linked respiration reduced the Krt10:Krt14 ratio in control keratinocytes, and *PPIF* KD cells failed to differentiate efficiently under any treatment condition, consistent with their already-diminished ROS and respiratory output. An attractive additional possibility, which our data do not yet address, is that CypD participates in a feed-forward relationship with the epidermal Ca^2+^ gradient. The mPTP is a conduit for rapid Ca^2+^ efflux from the matrix (*9*), and the differentiation stimulus used throughout this study is extracellular Ca^2+^ elevation. mPTP activity may therefore both respond to and shape the cytosolic Ca^2+^ signalling that patterns the stratifying epidermis. Future studies should directly measure both mitochondrial and cytosolic Ca^2+^ handling dynamics in *PPIF*-perturbed keratinocytes to test this.

Our morphological data present an apparent tension that merits comment. In healthy human skin, keratinocytes of the spinous layer displayed greater mitochondrial mass but significantly reduced aspect ratio and increased roundness relative to basal keratinocytes, consistent with the DRP1-dependent fragmentation and subsequent NIX-mediated mitophagy described during terminal differentiation (*8*). However, *PPIF* KD keratinocytes displayed a significantly higher, and *PPIF* OE a significantly lower aspect ratio, indicating that CypD levels track with the fragmented morphology characteristic of differentiating cells rather than opposing it. One interpretation is that CypD-dependent mPTP activity is permissive for, or acts in parallel with, the DRP1-NIX axis, with transient depolarisation providing a mitophagy-priming signal.

Distinguishing whether mPTP opening lies upstream of DRP1 recruitment, downstream of fission, or on an independent arm converging on the same differentiation output will require epistasis experiments combining *PPIF* perturbation with DRP1 or NIX loss. We note that this question connects directly to our recent observation that mitophagy drives metabolic reprogramming in migrating keratinocytes during wound healing (*19*), and that restoring oxidative respiration and a more elongated mitochondrial phenotype promoted keratinocyte homeostasis in Darier disease (*20*) suggesting that mitochondrial remodelling may serve as a common switchboard through which keratinocytes commit to distinct fates.

The behaviour of CypD in psoriasis requires careful interpretation. Psoriatic epidermis is characterised by hyperproliferation and impaired terminal differentiation (*17*), yet we observed significantly elevated *PPIF* expression in differentiated keratinocyte clusters from lesional biopsies – superficially the opposite of what a straightforward pro-differentiation model would predict. This may be explained by the fact that elevated *PPIF* levels may represent a compensatory response within keratinocytes whose differentiation is blocked by upstream inflammatory signalling, an interpretation supported by our finding that *PPIF* was positively co-expressed with keratinisation and differentiation genes in lesional supraspinous cells. In addition, the cells attempting to differentiate are precisely those expressing the greatest levels of *PPIF*. Alternatively, the lesional increase may reflect the expanded and dysregulated suprabasal compartment of psoriatic epidermis rather than an increase in per-cell differentiation competence (*21*). A related consideration is our observation that *PPIF* OE increased, and *PPIF* KD decreased Ki-67 positivity, indicating that CypD levels correlate positively with proliferation as well as differentiation. Rather than contradicting our model, this may indicate that CypD supports the overall bioenergetic capacity required for both processes, consistent with the coupled reduction in oxidative and glycolytic metabolism observed upon *PPIF* KD. Disentangling the proliferative and differentiative contributions of CypD will require temporally controlled perturbation within a stratifying system.

These findings extend our previous work implicating CypD in cutaneous biology, in which CypD upregulation was associated with improved keratinocyte and fibroblast migration as well as ECM remodelling during wound healing (*15*). Taken together with the present study, we propose CypD as a recurring node at which mitochondrial state is converted into keratinocyte fate decisions. It is notable that the directionality of CypD function appears context-dependent across cell types, wherein inhibition of CypD and mPTP opening was recently shown to promote the survival of senescent cells (*14*), whilst CypD loss restrains rather than protects the differentiation programme in this study. As keratinocyte differentiation is a form of functional programmed cell death, this may be an explanation as to why mPTP activity is increased in keratinocyte differentiation, whilst being inhibited in myocyte differentiation(*16*). This argues against a single, universal consequence of mPTP modulation, and in favour of outcomes determined by the metabolic and signalling context in which the mPTP operates.

Several limitations should be acknowledged. Firstly, as our *in vivo* work used whole-body rather than epidermis-specific *Ppif* KO mice, we therefore cannot exclude the potential existence of systemic metabolic contributions to the observed epidermal thinning, nor establish that the phenotype is cell-autonomous to keratinocytes. Our *in vitro* work relied on monolayer HEKa cultures differentiated by Ca^2+^ switch, which recapitulates early differentiation but not the spatial organisation of a stratifying epidermis. Hence, we were unable to study later and terminal stage differentiation in these models. As such, future studies should attempt organotypic or reconstructed human epidermis models in order to specifically investigate the role of CypD and mPTP opening on epidermal stratification and cornification, as well as early commitment. Of note, we did not include a pharmacological arm using CypD inhibitors such as cyclosporin A (*22*) or alisporivir (*23*), which would test whether acute inhibition phenocopies genetic *PPIF* loss. As such, future studies aiming to determine the therapeutic potential of CypD inhibition, for example in the context of psoriasis or atopic dermatitis treatment, should seek to use those.

In conclusion, our findings presented in this study suggest that controlled opening of the mPTP promotes metabolic reprogramming and ROS production, which is beneficial for the earlier stages of keratinocyte differentiation.

## Methods and materials

### Ethics

This study was approved by Stockholm Regional Ethics Committee and executed in agreement with the Helsinki Declaration. Informed consent was obtained from all the research subjects. Approval for *Ppif* mouse work was obtained from the UCLA Institutional Animal Care and Use Committee (approval 2016-018-11).

### Human samples

Healthy volunteers (>60 years of age) were enrolled at Karolinska University Hospital Dermatology Clinic, Stockholm, Sweden. Full-thickness skin biopsies were acquired with a 4mm biopsy punch in two adjacent spots 2cm apart on the distal lower leg of the healthy volunteers.

#### Cell culture

Adult human epidermal keratinocytes (HEKa) (Thermo Fisher Scientific) were cultured in EpiLife serum free media supplemented with human keratinocyte growth supplement (HKGS) (both Thermo Fisher Scientific) and antibiotics (100 units/mL penicillin and 100 μg/mL streptomycin) (Thermo Fisher Scientific) in an incubator maintained at 37°C and 5% CO_2_.

#### Transfection and treatments

*PPIF* KD was performed using 25 nM locked nucleic acid (LNA) long RNA GapmeR antisense oligonucleotides (Qiagen) by transfection with Lipofectamine RNAiMax (Thermo Fisher Scientific), with non-targeting GapmeR (Qiagen) as control (Neg). For *PPIF* OE, cells were transfected with *PPIF* human-tagged ORF clone (NM_005729) (Origene) by Lipofectamine 3000 (Thermo Scientific Fisher), with pCMV6 vector (Origene) acting as a non-targeting control. For experiments testing the effect of metabolism and mitochondrial ROS inhibitors on keratinocyte differentiation, cells were pre-treated with 50mM 2-DG (Thermo Fisher Scientific), 1µM oligomycin (Thermo Fisher Scientific), and 10µM MitoTEMPO (Sigma-Aldrich) for 6 hours in normal Ca^2+^ medium, before increasing to high (2mM) Ca^2+^ concentration in media by addition of calcium chloride (Thermo Fisher Scientific).

### Mouse models

C57BL/6J mice were obtained from The Jackson Laboratory and fed a chow diet (NIH-31M diet) from Taconic Biosciences. Whole-body *Ppif*-KO and littermate WT mice were produced from heterozygous breeding pairs derived from a male KO mouse (stock no. 009071, B6;129-Ppiftm1Jmol/J; The Jackson Laboratory) and a female WT control mouse (stock no. 101045, B6129SF2/J; The Jackson Laboratory). Mice were housed at the UCLA Animal Resources Facility in a 12-hour/12-hour light-dark cycle and maintained at 20°C–22.2°C. Animals were provided water and food *ad libitum*.

### Single-cell RNA-sequencing analysis

Processed single-cell RNA-seq count matrices from 33 skin biopsies (8 healthy, 11 psoriatic non-lesional and 14 psoriatic lesional) were obtained from the Gene Expression Omnibus (GSE173706) (*18*). Analyses were performed in R (v4.6.1) using Seurat (v5.5.1). Per-sample matrices were combined (96,088 cells, 33,538 genes), and Ensembl identifiers were converted to gene symbols using org.Hs.eg.db, with remaining unmapped identifiers annotated using EnsDb.Hsapiens.v86. Cells with fewer than 200 detected genes, and genes detected in fewer than 3 cells, were removed at object creation. The chemistry of each library was therefore determined by matching its cell barcodes against the 10x v2 (737K-august-2016) and v3 barcode whitelists. Every library matched one whitelist completely, identifying 17 v2 and 16 v3 libraries. All healthy libraries were v3.

Cells with fewer than 500 UMIs or 100 detected genes, or more than 10% mitochondrial reads, were excluded. Data were log-normalised, 2,000 variable features were selected, and data were scaled and reduced by PCA. Libraries were integrated by chemistry using canonical correlation analysis (IntegrateLayers, CCAIntegration). The first 20 integrated dimensions were used for graph-based clustering (resolution 0.5) and UMAP. Major cell types were annotated using the markers reported in the original publication (*18*): keratinocytes (*KRT14, KRT1, DMKN*), melanocytes (*DCT, TYRP1, PMEL*), eccrine gland cells (*PIP, DCD, MUCL1*), endothelial cells (*PECAM1, CDH5, CLDN5*), fibroblasts (*DCN, COL1A1, COL1A2*), smooth muscle cells (*ACTA2, TAGLN, MYL9*), nerve cells (*MPZ, PLP1, S100B*), T cells (*CD3D, CD3E, TRAC*), myeloid cells (*CD74, HLA-DRA, HLA-DPB1*) and mast cells (*CPA3, TPSAB1, CTSG*). Two small clusters co-expressing markers of multiple lineages were classified as doublets and removed, leaving 83,101 cells. Interfollicular keratinocytes were subset for re-analysis. Proliferating keratinocytes (*MKI67, TOP2A, CDK1*) and appendage-associated keratinocytes (*SOX9, KRT17, KRT75*) were excluded. The remaining keratinocytes were re-normalised, re-integrated by chemistry and re-clustered using the same parameters. Clusters were then assigned to the three differentiation states defined by in the original publication (*18*): basal (*COL17A1, DST, KRT15*), spinous (*KRT6A, KRT6B, KRT16*) and supraspinous (*SLURP1, KLK7, KRT2*). These were supplemented with *KRT5/KRT14*, *KRT1/KRT10* and *FLG*, as the *KRT6/KRT16* spinous markers are induced in psoriasis and absent from healthy spinous keratinocytes. One cluster lacking specific markers and dominated by highly abundant ambient transcripts was removed as low quality, leaving 46,005 keratinocytes.

### scRNA-seq expression and Pseudotime analysis of PPIF in keratinocytes

Raw counts were summed per sample and differentiation state. Sample-state combinations with fewer than 20 cells were excluded. This removed healthy samples NS-AR001 and NS-AR008, leaving 6 healthy, 11 non-lesional and 14 lesional samples. *PPIF* expression was expressed as log2(CPM + 1). Within each condition, differentiation states were compared using linear mixed models with sample as a random effect (lmerTest; log2CPM ∼ state + (1 | sample)), with pairwise contrasts from emmeans (Satterthwaite degrees of freedom, Holm correction). To test for a trend with differentiation, a combined model treated state as an ordered numeric variable (basal = 1, spinous = 2, supraspinous = 3): log2CPM ∼ state × condition + chemistry + (1 | sample). Condition-specific slopes and their differences were estimated with emtrends. Sensitivity analyses required at least 50 cells per sample-state combination, or restricted the analysis to v3 libraries.

For Pseudotime analysis of *PPIF,* trajectories were inferred separately for each condition with Slingshot on the first 20 integrated dimensions, using differentiation states as cluster labels, with basal as the start and supraspinous as the end state. Pseudotime was rescaled to 0–1 and rank-transformed within each condition. *PPIF* expression along Pseudotime was visualised with generalised additive model smoothing (mgcv; cubic regression spline with shrinkage). Statistical inference was based on the pseudobulk analyses.

*PPIF* expression was then compared between conditions within each keratinocyte differentiation state using edgeR quasi-likelihood pseudobulk models, with filterByExpr gene filtering (*PPIF* always retained) and TMM normalisation. Comparisons involving healthy skin used the design ∼ 0 + condition + chemistry. Lesional vs non-lesional was additionally tested in a paired design (∼ patient + condition), using patients who contributed both sample types to a given state (9–11 pairs per state).

In *PPIF* co-expression analysis, keratinocytes were aggregated into metacells. Within each sample and differentiation state, cells were partitioned into groups of approximately 25 by k-means clustering on the first 20 integrated dimensions, and their raw counts were summed. Within each condition and differentiation state, genes detected in at least 10% of metacells were log2(CPM + 1)-transformed. Sample identity and mean metacell Pseudotime were then regressed out, so that correlations reflected co-variation with *PPIF* within donors and independent of position along the differentiation trajectory. Spearman correlations with *PPIF* were computed on the residuals, with p-values from the t-distribution (degrees of freedom adjusted for the covariates) and Benjamini–Hochberg correction within each group. Genes with FDR < 0.05 and |ρ| ≥ 0.3 were considered significantly co-expressed. Gene set enrichment analysis was performed with fgsea on genes ranked by their correlation with *PPIF* in each condition and state, against GO Biological Process gene sets from MSigDB (15–500 genes per set; eps = 0). For each condition and state, the ten pathways with the lowest p-values are shown.

### RT-qPCR

Total RNA was extracted from cells using Trizol reagent (Thermo Fisher Scientific). After determining the sample quality, reverse transcription was performed using the RevertAid First Strand cDNA Synthesis Kit (Thermo Fisher Scientific). Gene expression was quantified by SYBR Green expression assays (Thermo Fisher Scientific) and normalized with β-actin. The primer information used in these experiments are listed in **Table 1**.

**Table 1.**
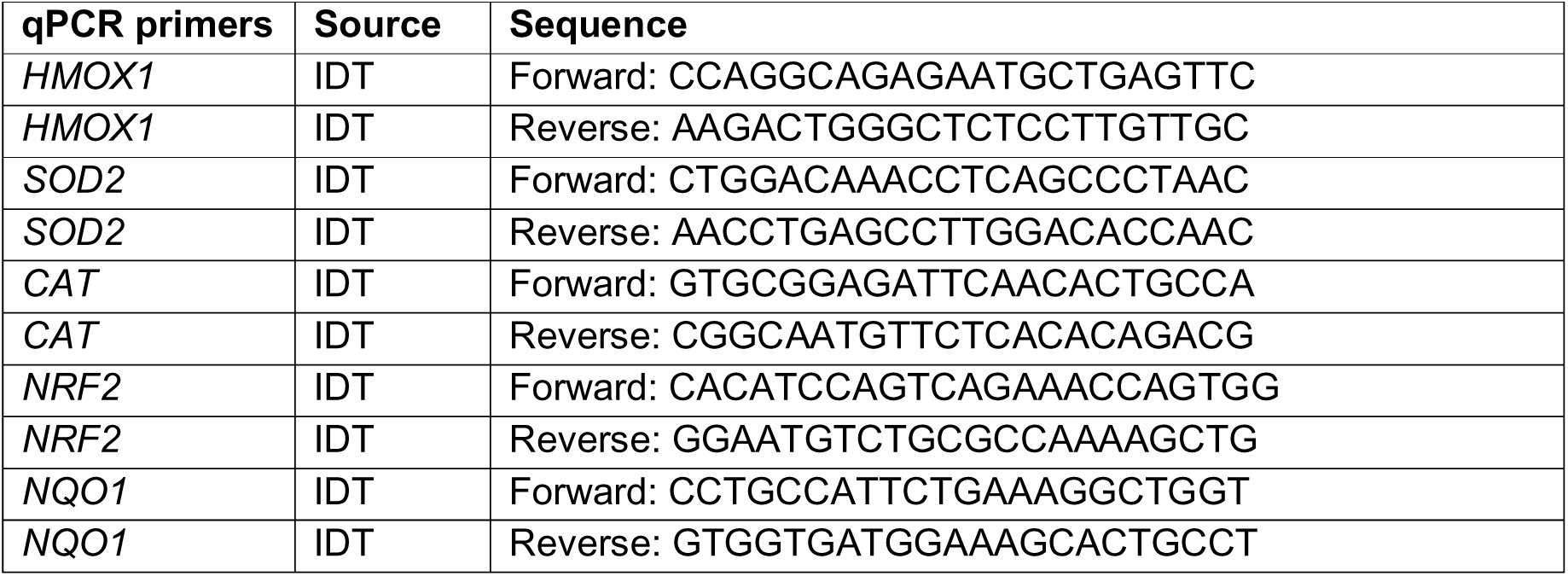
List of primers.

### Protein extraction and western blotting

Whole cell lysate fractions were isolated from HEKa as follows: cell pellet obtained was resuspended in RIPA buffer (Thermo Fisher Scientific) and kept on ice for 30 minutes with the inversion at 10-minute intervals. Resuspended cells then were centrifuged at 13000g for 10 minutes and the cell supernatant was subsequently used for western blotting. Isolated subcellular fractions (30-50ng) were loaded on 4-20% gradient SDS polyacrylamide gels (Biorad) and ran at 80V followed by 120V for 60-90 minutes. Gel was transferred onto nitrocellulose membrane and blocked in 5% skim milk (Thermo Fisher Scientific) or 5% bovine serum albumin (Thermo Fisher Scientific) diluted in TBST (Tris Buffered Saline with 0.05% Tween20) followed by incubation with primary antibody at 4°C overnight with slow shaking. On the next day, membranes were washed with TBST three times for ten minutes, incubated with HRP-conjugated secondary antibody for 1 hour, washed with TBST, and detected with femto ECL solution (Thermo Fisher Scientific). The Anti-rabbit or Anti-mouse secondary antibody was used at 1:5000 dilution. Information about antibodies used in these and other experiments are described in **Table 2**.

**Table 2.** List of antibodies.

| **Antibody** | **Source** | **Catalogue** |
|---|---|---|
| Cyclophilin D | Abcam | ab110324 |
| Keratin 10 | Dako | M7002 |
| Keratin 14 | Thermo Fisher Scientific | MA5-11599 |
| β-actin | Sigma-Aldrich | A3854 |

#### Transmission electron microscopy

Skin samples were obtained from WT, *Ppif*^+/-^, and *Ppif^-/-^* mice, as well as healthy human biopsies with 4 mm punch biopsy and fixed in glutaraldehyde before TEM assessment of epidermal thickness. Briefly, TEM was performed after the fixation, dehydration, and embedding of skin samples on ultrathin (60 nm) sections using a FEI Technai G2 transmission electron microscope at the Biovis imaging facility at Uppsala University, (Uppsala, Sweden).

### H&E histochemistry

WT, *Ppif*^+/-^, and *Ppif^-/-^* FFPE trunk and ear skin biopsies were sectioned at 10μm thickness and stored at room temperature (RT). Following sectioning of FFPE blocks, 10µm sections were stained by haematoxylin and eosin (H&E) histochemistry (Klinisk Patologi, Akademiska Sjukhuset, Uppsala, Sweden) as standard and imaged on Nikon Eclipse NI-E. Epidermal thickness (μm) was calculated for each sample using ZEISS Zen Blue software.

### Krt10 immunohistochemistry

WT, *Ppif*^+/-^, and *Ppif^-/-^* FFPE trunk and ear skin biopsies were sectioned at 10μm thickness and stored at RT. After incubation for 60 minutes at 65°C, the sections were de-parrafinised and rehydrated as standard. Next, sections were washed in TBST three times for five minutes, followed by antigen retrieval in 10mM sodium citrate pH 6.0 for 7 minutes. Next, sections were blocked with 10% bovine serum albumin (BSA) (Thermo Fisher Scientific) for 1 hour at RT before another wash cycle. Sections were then incubated with primary antibody for 1 hour at RT (diluted in 10% BSA) and then washed. After washing, sections were incubated with secondary antibody for 1 hour at RT, washed, then incubated with 1μg/ml Hoechst 33342 (Thermo Fisher Scientific) for 5 minutes at RT. Finally, after another wash cycle, sections were mounted on coverslips with EcoMount (Biocare) and stored at 4°C until imaging.

### Live cell mitochondrial morphology and membrane potential staining

HEKa were seeded into μ-slide eight-well glass bottom plates (ibidi) and allowed to rest for 24 hours. In order to quantify mitophagy, mitochondrial mass, and mitochondrial morphology at different stages of wound healing, cells were stained with 100nM MitoTracker Green (MTGr) and 100nM Tetramethylrhodamine (TMRE) (both Thermo Fisher Scientific) for 15 minutes. After staining, the dye was washed out with three rinses of Dulbecco’s Phosphate Buffered Saline (DPBS) (Thermo Fisher Scientific). Finally, a 100nM TMRE imaging bath was added before the cells were imaged at 63x magnification.

#### mPTP opening assay

Calcein fluorescence was measured using the image-iT live mitochondria permeability transition pore kit (Thermo Fisher Scientific). In total, 30,000 cells were seeded in μ-slide eight-well glass bottom plates (Ibidi). The next day, cells were loaded with Calcein AM (1 μM), MitoTracker Red CMXRos (500 nM) (Thermo Fisher Scientific) and Hoechst for 15 minutes with or without CoCl_2_ (1 mM) in HBSS (Sigma-Aldrich). Cells were then washed with HBSS, and images were taken with a Zeiss LSM 780 confocal microscope using a ×63 objective. Fluorescence intensity was analysed on ImageJ 1.3a software.

### Confocal microscopy and image analysis

IHC and live cell imaging was performed on a Nikon Eclipse NI-E and Zeiss LSM880 with airyscan respectively. The Mitochondria Analyzer ImageJ plugin(*24*) was used to quantify mitochondrial mass, aspect ratio (AR), and form factor (FF). All images were acquired as Z-stacks at 63x magnification. Three biological repeats with 15 cells for each category were acquired analysed.

### Statistical Analysis

Statistical significance was determined by two tailed Student’s t-test. The significance among two group was determined by paired or unpaired t-tests, and by Two-way ANOVA for multiple groups, both on GraphPad Prism Version 7. P-value < 0.05 was determined to be statistically significant.

## Data availability and reproducibility

The datasets generated and/or analysed during the current study are available from the corresponding authors on reasonable request.

## Acknowledgements

This work was supported by grants from Hudfonden, Vetenskaprådet, SSMF, Åke Wibergs Stiftelse, LEO Foundation, ALF Medicin Stockholm, Jeanssons Stiftelse, Wallenberg Foundation, Tore Nilssons Stiftelse, Stiftelsen Lars Hiertas Minne, IBSA Foundation, and Stiftelsen Sigurd och Elsa Goljes Minne.

## Author contributions

Conceptualisation: EB-W, JDW; Formal analysis: MH, MT, RB, NW; Funding acquisition: EB-W, JDW; Investigation: MH, MT, RB, EPT, CS, OSS, NW; Supervision: EB-W, JDW; Writing – original draft preparation: MH, MT; Writing – review and editing: MH, MT, RB, EPT, CS, OSS, NW, EB-W, JDW.

## Declaration of generative artificial intelligence (AI) or large language models (LLMs)

The authors declare that AI was used in this manuscript for proofreading, spelling, and grammar. The authors take full responsibility for the content of this publication.

## Supplementary Figure legends

**Supplementary Figure 1 – Epidermal differentiation is associated with increased CypD expression and mPTP activity, related to Figure 1**.

(**a**) Venn-diagrams depicting the amount of genes significantly co-expressed with *PPIF* in the different conditions and keratinocyte clusters.

(**b-d**) Enrichment analysis of the top significantly upregulated genes co-expressed with *PPIF* in keratinocyte clusters in healthy as well as lesional and non-lesional psoriasis samples.

(**d-g**) Representative fluorescence images and (**f-g**) quantification (mean ± SEM) of live cell mitochondrial morphology and ΔΨ^m^ imaging in undifferentiated and differentiated HEKa.

Scale bar = 5µm. MTGr = MitoTracker Green.

**Supplementary Figure 2 – *PPIF* expression modulated HEKa cell mitochondrial morphology, related to Figure 2**.

(**a-b**) Quantification (mean ± SEM) of mitochondrial mass (%), aspect ratio, and form factor in

(**a**) Neg and *PPIF* KD HEKa, as well as (**b**) pCMV6 and *PPIF* OE HEKa. Each dot represents the average of each biological repeat containing 15 cells. Paired t-test. **** = p < 0.0001, * = p < 0.05.

**Supplementary Figure 3 – Impaired epidermal differentiation in *Ppif* knockout mouse models. Related to Figure 3.**

(**a**) Representative H&E and (**b**) quantification (mean ± SEM) of epidermal thickness in WT,

*Ppif^+/-^* and *Ppif^-/-^* ear skin. Scale bar = (full size), (zoom).

(**c**) Representative fluorescence images and (**d**) quantification (mean ± SEM) of Krt10 thickness in WT, *Ppif^+/-^* and *Ppif^-/-^* ear skin. Scale bar = 200µm (full size), 50µm (zoom). One-way ANOVA. *** = p < 0.001, ** = p < 0.01. Each dot depicts a biological replicate.

## Supplementary Tables

