## Supplemental Figures for "mPTP regulator Cyclophilin D modulates keratinocyte metabolism and reactive oxygen species levels to promote epidermal differentiation"

### scRNA-Seq analysis (GSE173706) of *PPIF* in healthy and psoriasis (lesional and non-lesional) human skin keratinocytes

**a**

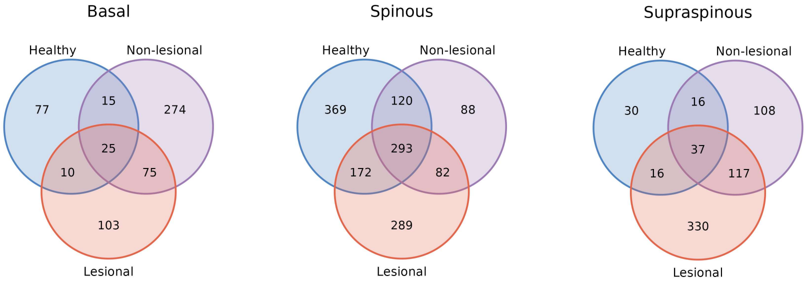



**b**

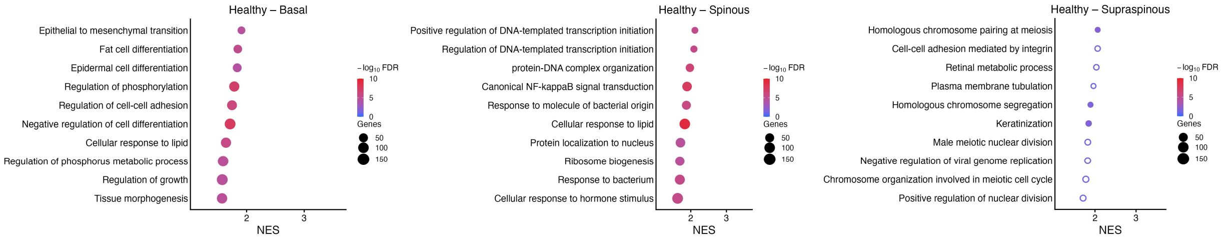



**c**

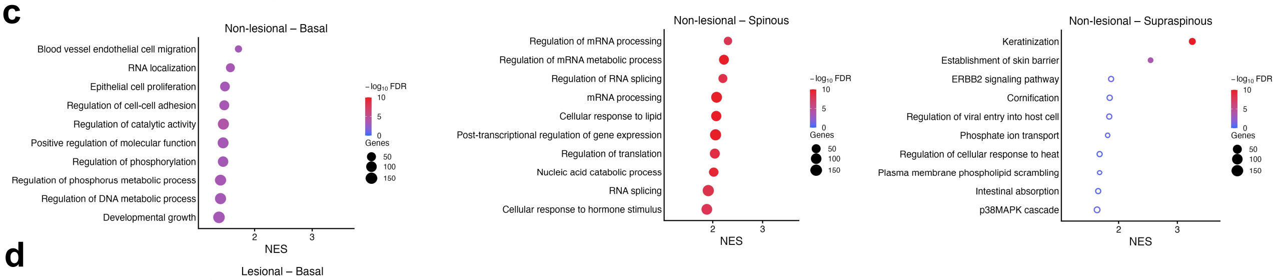



**d**

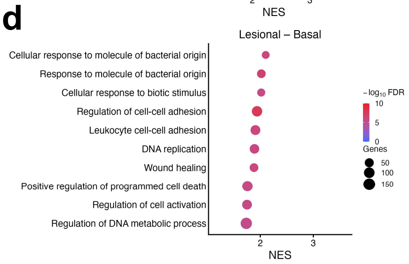



### Mitochondrial morphology in undifferentiated and $Ca^{2+}$-differentiated HEKa

**e**

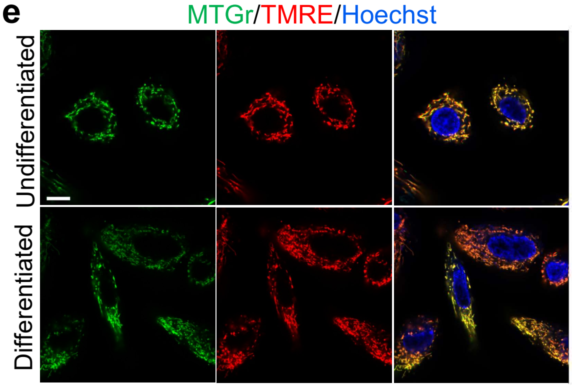



**f**

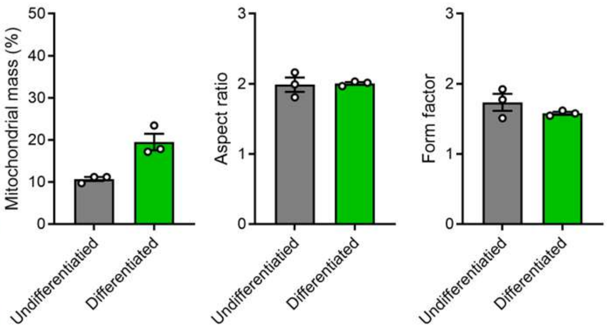



**g**

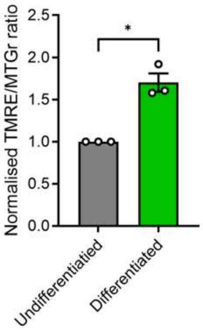

### Mitochondrial morphology in *PPIF* KD and OE HEKa

**a**

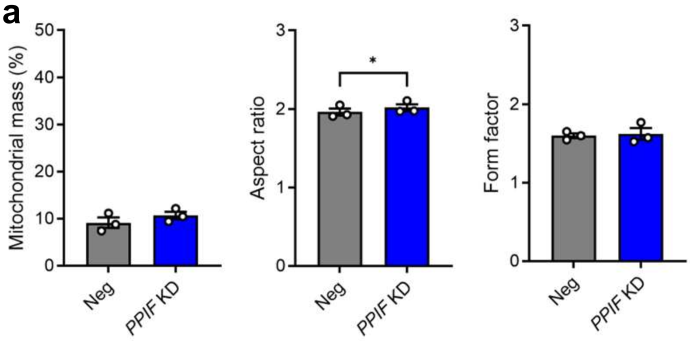


**b**

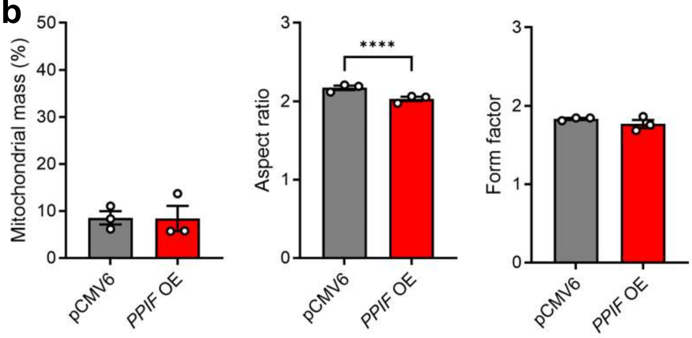

### Epidermal thickness and keratinocyte differentiation in mouse ear skin

**a**

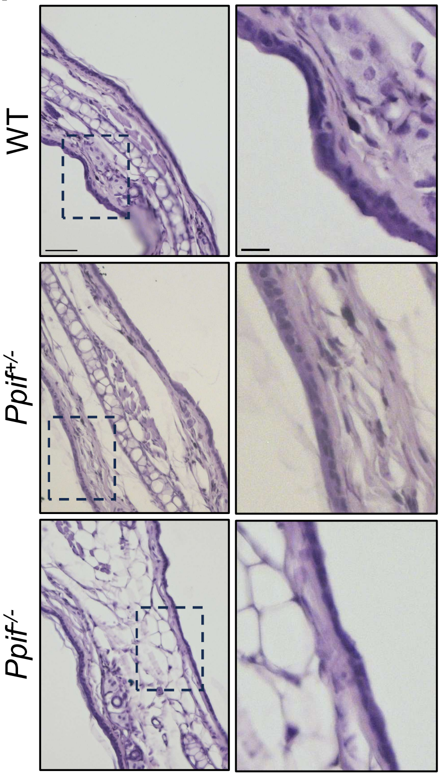


**b**

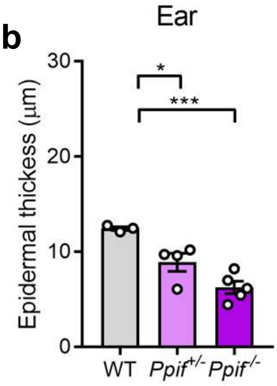


**c**

Krt10/DAPI

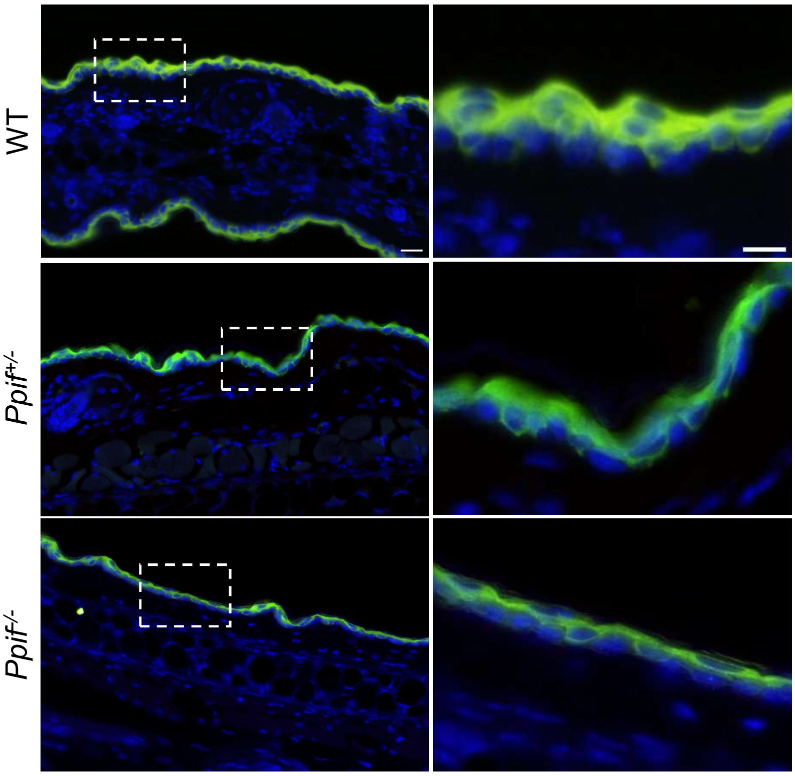


**d**

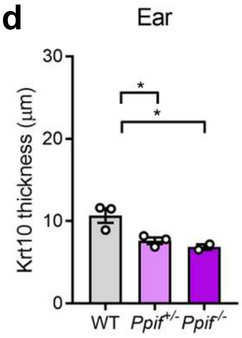
